# Differences attributed to bilingualism track population background, not bilingual status

**DOI:** 10.64898/2026.11.29.769163

**Authors:** Xuanyi Jessica Chen, Maxwell Salvadore, Esti Blanco-Elorrieta

## Abstract

Whether bilingualism reshapes the brain has been debated for over a decade, with studies reporting structural increases, decreases, and null effects. This inconsistency is often attributed to sample and method heterogeneity. We argue it is substantive: an effect is attributable to bilingualism only if it replicates across independent bilingual populations. We scanned English and Mandarin monolinguals and Mandarin–English and Spanish–English bilinguals (N = 115) with anatomical, resting-state, and diffusion-weighted MRI, and examined gray and white matter volume, cortical thickness, white matter integrity and resting-state connectivity. Across univariate contrasts, single-subject pattern analysis, and continuous models of language experience, with Bayesian evidence for the non-replication, no signature of bilingualism generalized across populations. Differences between bilinguals and monolinguals tracked the groups compared, not bilingual status. Bilingualism per se produces no consistent neuroanatomical signature, what has been attributed to it belongs to the languages and populations from which samples are drawn.

## Introduction

More than half the world’s population speaks more than one language, and whether this experience reshapes the brain has become one of the most consequential questions in the neuroscience of language. The proposal that bilingualism induces its own neuroanatomical adaptations (i.e., distinct changes in gray matter, white matter, and connectivity arising from the demands of managing two languages) has shaped theories of neuroplasticity, informed models of cognitive reserve in aging, and entered public and educational discourse about the value of raising and teaching children bilingually. Given these stakes, the empirical foundation for a distinct “bilingual brain” warrants unusual scrutiny.

Two decades of structural neuroimaging have produced effects in nearly every direction. Bilingualism has been associated with increases in gray matter density, volume and cortical thickness^1–4^, with decreases^5^, and with white matter integrity and connectivity differences that themselves split between increases^6,7^, decreases^8^, and null results for common indices like fractional anisotropy (FA)^9^. Meta-analyses also showed either no consistent results or effects specific to a limited age of second language acquisition^10,11^. Recognizing that bilingual experience is graded and dynamic rather than categorical, a substantial body of more recent work has related brain structure to more continuous measures of language experience (i.e., age of acquisition, proficiency, immersion, and the intensity and diversity of language use) and has reported experience-dependent, sometimes non-linear structural change. The most robust of these effects is a non-linear restructuring of the caudate nucleus with increasing bilingual experience, reported and partially replicated sometimes^12–14^ but not others^15,16^, with further experience-graded effects described in the putamen, thalamus, pallidum, accumbens, and hippocampus^13,15–17^. These studies reframed the question productively: not whether bilinguals differ from monolinguals as categories, but how the degree and kind of bilingual experience shape neural structure. Based on these empirical findings, theoretical frameworks, including the Adaptive Control Hypothesis^18^, the Bilingual Anterior-to-Posterior and Subcortical Shift model^6^, the Dynamic Restructuring Model^19^, and the Unified Bilingual Experience Trajectory model^20^, formalize the expectation that bilingual experience drives systematic, experience-modulated change in regions and networks supporting language and cognitive control.

This progress, however, leaves one inference untested. Most of these studies characterize experience-driven variation within a single bilingual population, drawn from a particular background. Such designs cannot determine whether the structural correlates they identify are consequences of bilingual experience per se, which should recur in any bilingual population, or of the specific languages and populations sampled, which need not. The reason is that a single bilingual group confounds being bilingual with being this particular population of bilinguals: its members share not only bilingualism but also common language-specific knowledge, and sometimes even a common first language, ancestry, developmental environment, and educational background. An experience-graded effect observed within one such group is equally consistent with an effect of bilingualism and with an effect of the language or population in which that experience was acquired. These accounts make different predictions, but the difference is invisible within any single population.

The two accounts diverge sharply, however, across populations. If bilingualism constitutes a genuine neuroanatomical category or continuum, it carries a strong and testable set of commitments: 1) bilingual groups should resemble one another whatever languages they speak, 2) monolingual groups should resemble one another whatever language they speak, 3) the two should separate, and any difference found between a monolingual and a bilingual group should re-emerge when either group is replaced by a different population of the same kind. An effect driven instead by the specific languages or populations involved makes none of these commitments and should fail them systematically: brains would then organize by shared language and background rather than by bilingual status, so that any difference attributed to bilingualism dissolves once the populations being compared are exchanged. Replication across independent populations (i.e., holding bilingual status fixed while varying language and background) is the decisive test that separates an effect of bilingualism from an effect that confounds with the language experience of a specific bilingual group. This is a test that single-population designs, however sophisticated their modeling of experience, cannot perform.

We designed the present study around that test. In a large sample (N = 115), we scanned four groups: English monolinguals, Mandarin monolinguals, Mandarin–English bilinguals, and Spanish–English bilinguals. Importantly, all four groups were scanned on the same scanner with the same protocol, preprocessed with the same pipeline, and characterized with the same questionnaire. Differences in acquisition, preprocessing, and sample characterization across studies make any inconsistency between them difficult to interpret. By holding all of these constant, we ensure that if an effect fails to recur across our populations, the populations themselves (i.e., the languages spoken and the backgrounds from which the groups were drawn) are the only thing that differs. A difference qualifies as a signature of bilingualism only if it distinguishes monolinguals from bilinguals, cannot be explained by the population differences captured in the corresponding monolingual comparison, and re-emerges across monolingual and bilingual groups that share bilingual status but differ in language and background. The English and Mandarin monolingual groups, while matched on monolingual status, anchor both ends of the linguistic knowledge space that Mandarin–English bilinguals occupy. The Mandarin–English and Spanish–English pairs differ in typological distance from English and in the populations they sample. Any effect surviving across these varied comparisons therefore cannot be the product of a single language or population. To ensure that our conclusions reflect the phenomenon rather than a particular analytic choice, we characterized brain structure and task-independent function in five ways: (i) gray matter volume from voxel-based morphometry, (ii) gray and white matter volume from surface-based morphometry, (iii) cortical thickness from surface-based morphometry, (iv) white matter integrity indexed through fractional anisotropy, and (v) network-to-network resting-state connectivity. We interrogated each with converging categorical, single-subject, multivariate, and continuous analyses, the last relating brain structure to distinct dimensions of individual language experience, on the terms the current models themselves propose. Throughout, we treated non-replication as a claim requiring positive evidence, not as a default when significance was not reached.

Our results yield two conclusions the existing literature could not establish. First, across both categorical and continuous predictors, no structural or resting-state functional signature of bilingualism generalized across bilingual populations. Second, the anatomical signatures that do exist organize brains by language background rather than by bilingual status. Together these findings indicate that differences previously attributed to bilingualism reflect the specific languages and populations compared, and that bilingualism per se does not impose a consistent, generalizable signature on brain structure.

## Results

Across four groups (English monolinguals (n = 24) Mandarin monolinguals (n = 23), Mandarin–English bilinguals (n = 40), and Spanish–English bilinguals (n = 28)), we measured brain structure and resting-state function in five ways: gray matter volume from voxel-based (VBM) and surface-based (SBM) morphometry, cortical thickness from SBM, white matter fractional anisotropy (FA), and resting-state functional connectivity. We asked, for each measure, whether any difference associated with bilingualism generalizes across the two monolingual and two bilingual populations, or instead reflects the specific languages and backgrounds being compared.

### Differences between monolinguals and bilinguals do not generalize across bilingual populations

To distinguish effects of bilingualism from effects of population background, we applied a three-stage procedure. We first identified candidate regions of interest (ROIs) that differed between a monolingual and a bilingual group. We then removed regions in which that difference was reproduced between the two monolingual groups, since such regions reflect language or population background rather than bilingual status. Finally, we tested whether the surviving regions re-emerged when either the monolingual group or the bilingual group was replaced by a different population of the same kind. Only regions passing all three stages can be attributed to bilingualism, because only they distinguish monolinguals from bilinguals across populations sharing nothing but bilingual status.

The initial comparison between English monolinguals and Mandarin–English bilinguals recovered a substantial set of candidate regions, consistent with the single-group differences reported throughout the literature: 40 of 153 VBM volume ROIs, 2 of 165 SBM volume ROIs, 0 of 68 thickness ROIs, 0 of 76 FA ROIs, and 0 of 28 network-network connectivity measures differed between the two groups (FDR-corrected, q < .05; Fig. 1a). Had the analysis stopped here, as previous work comparing one monolingual to one bilingual group does, these differences across prefrontal, subcortical, and language-related regions would support the conclusion that bilingualism reshapes brain structure. However, most of these differences were also present between the two monolingual groups. Bayesian model comparison provided positive evidence that 85% of the candidate VBM ROIs, and all candidate SBM volume ROIs differed between English and Mandarin monolinguals (BFr < 1/3, Fig. 1b). After removing these background-related regions, only 6 VBM remained as candidate bilingualism effects.

**Figure 1.**
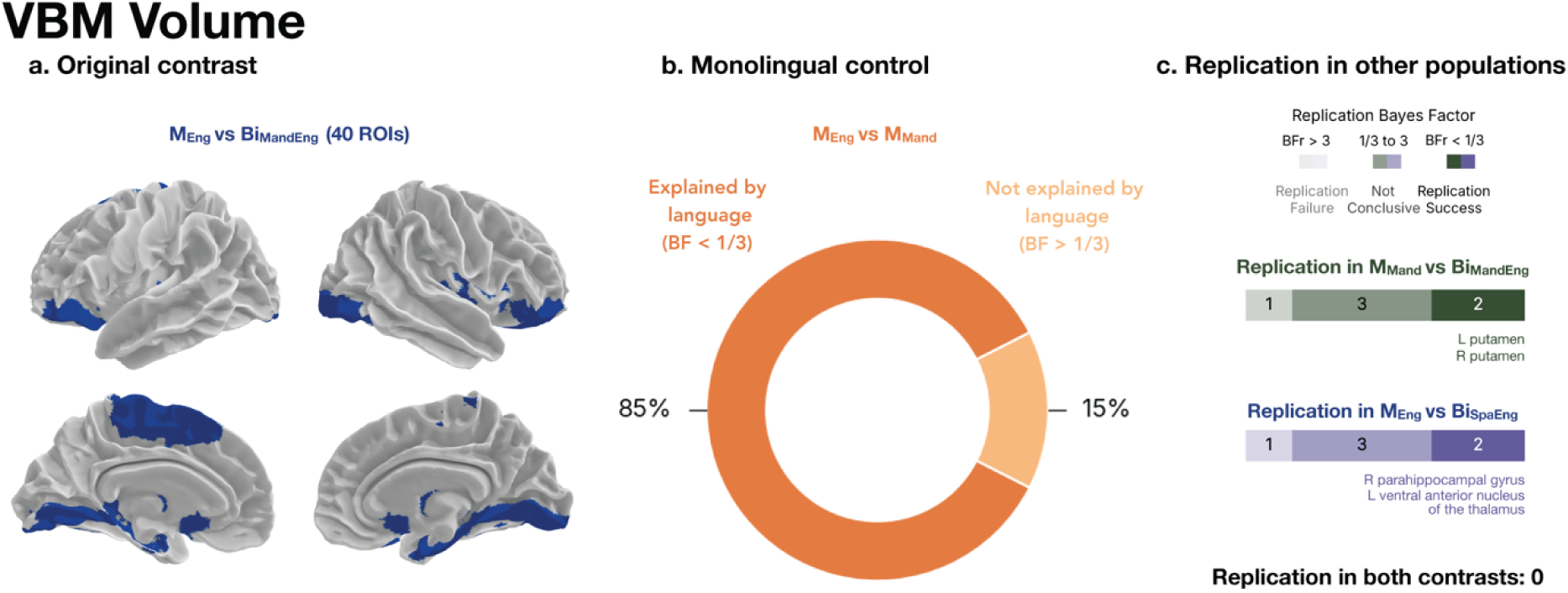
Most regions distinguishing monolinguals from bilinguals also distinguish the two monolingual groups. Three-stage procedure applied to VBM gray matter volume (153 AAL3 regions), primary seeding. a, Candidate regions differing between English monolinguals (n = 24) and Mandarin–English bilinguals (n = 40); OLS with age as covariate, FDR q < .05 (40 regions). b, Proportion of candidate regions in which the same difference was reproduced between English and Mandarin monolinguals (n = 23), assessed by replication Bayes factor; BF_SA < 1/3 indicates positive evidence that the effect is reproduced and the region is attributable to population background (34 of 40, 85%). c, Replication of the six remaining regions in the two contrasts not used for selection: Mandarin monolinguals vs Mandarin–English bilinguals, and English monolinguals vs Spanish–English bilinguals (n = 28). Bars show the number of regions with positive evidence for replication (BF_SA < 1/3), inconclusive evidence (1/3 ≤ BF_SA ≤ 3), and positive evidence against replication (BF_SA > 3). No region replicated in both contrasts.

Critically, these residual regions did not generalize to the other monolingual-bilingual comparisons. Of the regions surviving the monolingual control, 2 generalized to the Mandarin monolingual versus English–Mandarin bilingual comparison, and 2 generalized to the English monolingual versus Spanish–English comparison, but these were different regions, and none replicated in both contrasts. To rule out the possibility that the FDR threshold at stage 1 had excluded genuine effects, we repeated the procedure with candidate regions defined before correction. This more liberal criterion admitted 62 additional regions (VBM (19) + SBM Volume (25) + SBM Thickness (9) + DTI (7) + Connectivity (2)) but none of them survived generalization either (Figs. 2, 3). Restricting the sample to the 28 strict monolinguals and the 28 most multilingual participants did not change this picture: no measure differed between them after FDR correction under either categorical or continuous coding (Supplementary Tables 1, 2). Resting-state functional connectivity showed no differences between any monolingual and bilingual group, at the network-to-network level.

**Figure 2.**
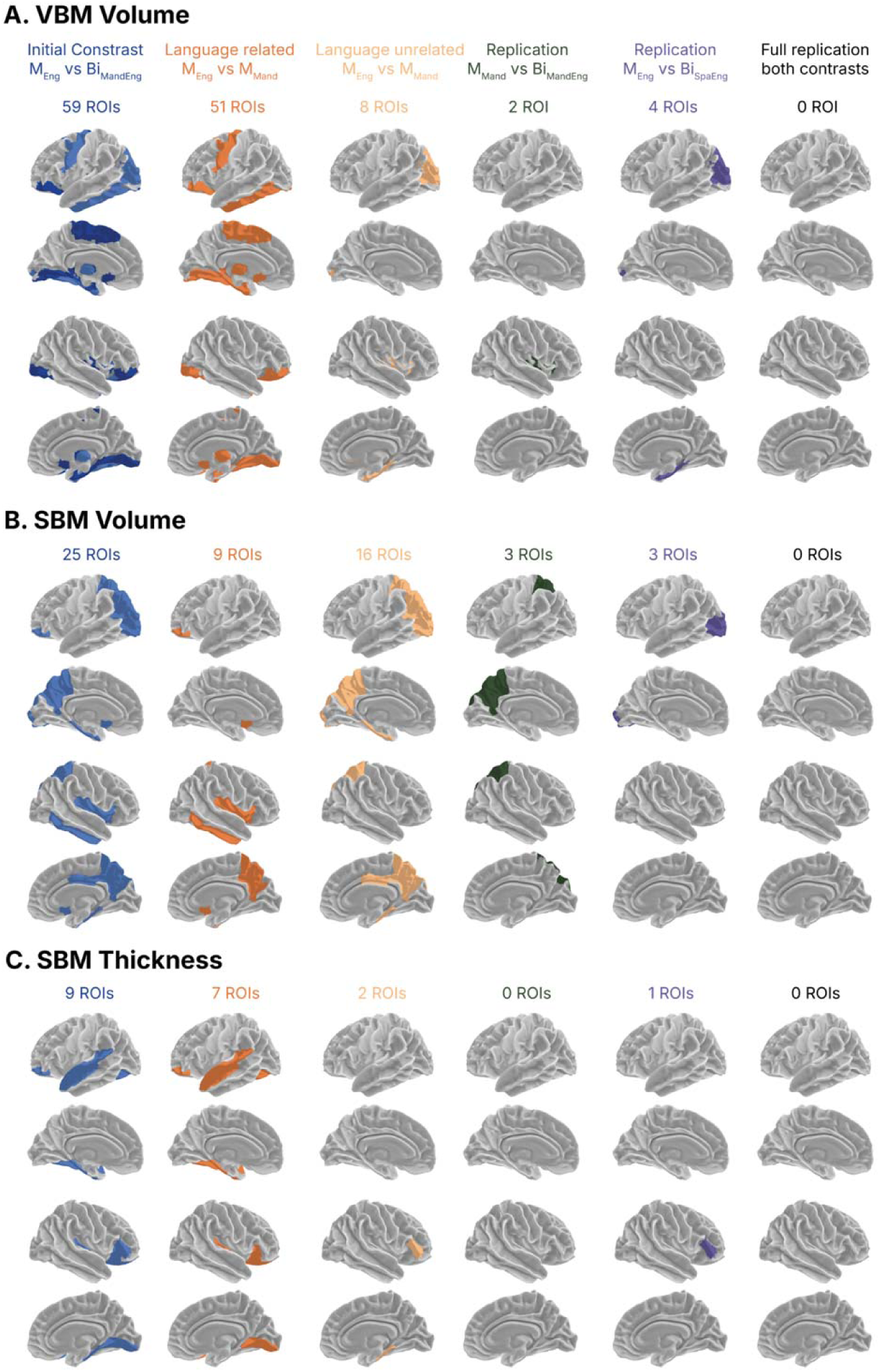
No structural region generalizes across populations under a liberal candidate threshold. Three-stage test for a generalizable effect of bilingualism. Stage 1: candidate regions differing between English monolinguals (n = 24) and Mandarin–English bilinguals (n = 40), OLS with age as covariate, at uncorrected p < .05 (a deliberately liberal threshold adopted to ensure correction had not excluded genuine effects). Stage 2: candidates in which the same difference was reproduced between English and Mandarin monolinguals (n = 23) were removed as attributable to population background (replication Bayes factor BF_SA < 1/3); the remainder were retained. Stage 3: retained regions were tested for replication in two contrasts not used for selection: Mandarin monolinguals vs Mandarin–English bilinguals, and English monolinguals vs Spanish–English bilinguals (n = 28), with BF_SA < 1/3 counted as successful replication. Columns, left to right: stage-1 candidates; removed at stage 2; retained; replication with the monolingual group replaced; replication with the bilingual group replaced; regions replicating in both. Colored regions meet that column’s criterion. a, VBM gray matter volume (153 AAL3 regions). b, SBM gray and white matter volume (165 FreeSurfer regions). c, SBM cortical thickness (68 regions). No region replicated in both contrasts.

**Figure 3.**
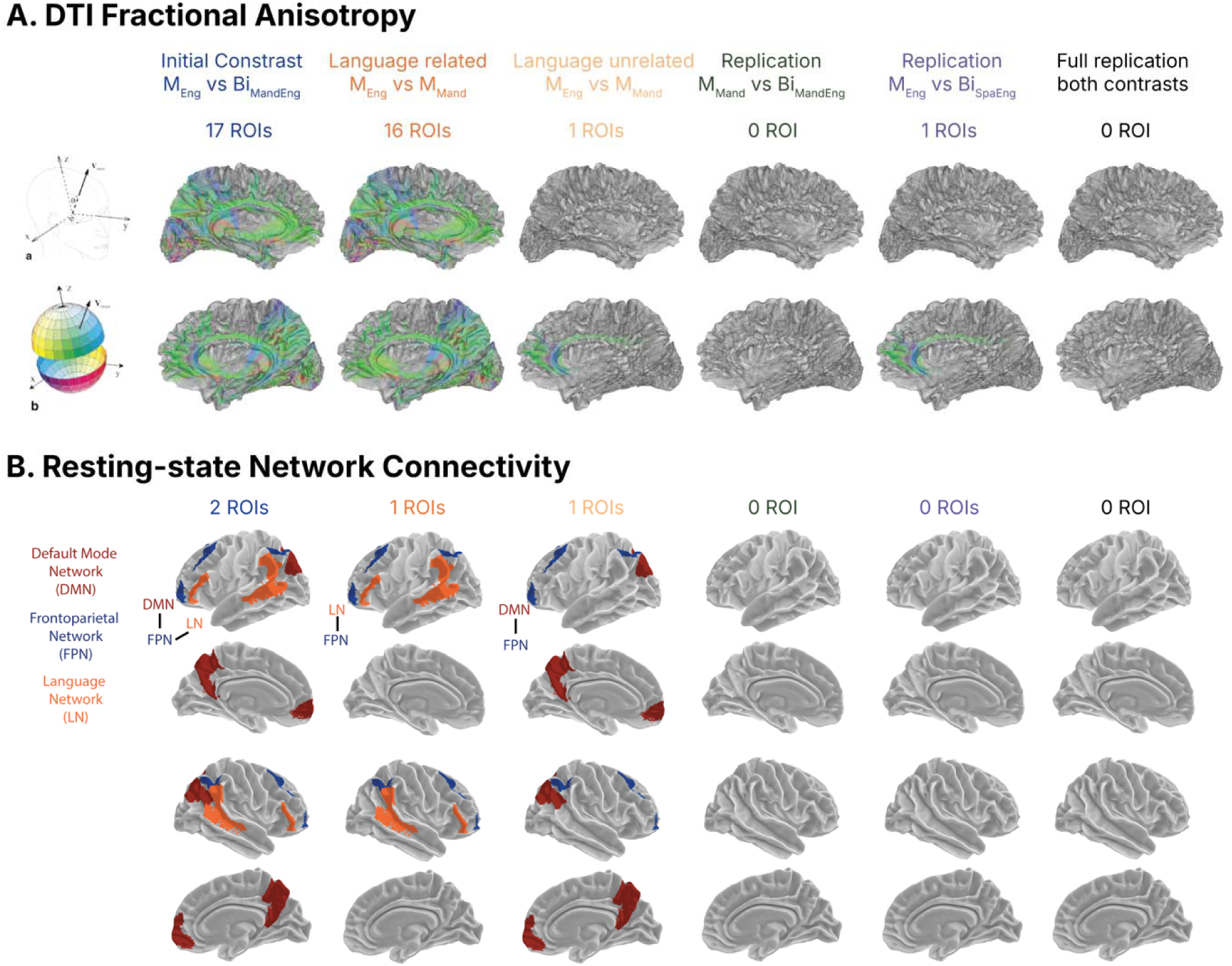
No white-matter or connectivity measure generalizes across populations. Three-stage test as in the structural analyses: stage-1 candidates differing between English monolinguals (n = 24) and Mandarin–English bilinguals (n = 40) at uncorrected p < .05; stage-2 removal of candidates reproduced between English and Mandarin monolinguals (n = 23; BF_SA < 1/3); stage-3 replication in Mandarin monolinguals vs Mandarin–English bilinguals and in English monolinguals vs Spanish–English bilinguals (n = 28). Columns as labeled. **a**, Fractional anisotropy averaged within 76 FreeSurfer white-matter regions; rendered tracts pass through the identified regions in one example participant and are illustrative only. **b**, Resting-state connectivity among seven cortical networks (28 network pairs). No measure replicated in both contrasts.

### The failure to generalize does not depend on population ancestry

A potential concern is that our candidate regions were defined by comparing populations that differ in ancestry and developmental background as well as in bilingualism (English monolinguals versus Mandarin–English bilinguals), which could obscure genuine bilingualism effects. To address this, we repeated the entire procedure seeding the candidate ROIs from an ancestry- and first-language-matched contrast: Mandarin monolinguals versus Mandarin–English bilinguals, two groups that shared ancestry and developmental background, and differ principally in bilingual experience.

This comparison isolates bilingualism from population background at the outset, and under it no candidate region survived FDR correction in any measure. Because a null at the first stage leaves nothing to carry forward, we relaxed the stage-1 threshold and took as candidates all regions differing at uncorrected p < .05: 8 of 153 VBM volume ROIs, 11 of 165 SBM volume ROIs, 5 of 68 thickness ROIs, 8 of 76 FA ROIs, and 2 of 28 network-to-network connectivity measures. None of these generalized to either additional monolingual–bilingual comparison (Supplementary Figs. 1, 2). The failure of bilingualism effects to replicate across populations therefore does not depend on which groups seed the analyses, and it is not an artifact of ancestry differences between the seeding groups.

### Brain structure organizes individuals by language background, not bilingual status

Group-level contrasts could obscure effects that are consistent at the individual level. If bilingualism produces a coherent anatomical profile, individual brains should carry that profile across regions: bilinguals should look bilingual-typical and monolinguals monolingual-typical, and members of a group should resemble one another more than they resemble the other group. We tested this directly at the single-subject level, using the regions identified in the initial English-monolingual versus English–Mandarin-bilingual contrast (40 VBM volume ROIs and 2 SBM volume ROIs; Fig 1).

For each participant, we constructed a vector of z-scored values of residual values after regressing out Age for each region and aligned each region to the direction of the group difference (Fig. 4A), so that a genuine categorical structure would appear as a coherent block of same-signed values separating monolinguals from bilinguals (Fig. 4B). The data did not show this structure. Both monolinguals and bilinguals displayed heterogeneous, mixed-sign profiles rather than group-typical blocks (Fig. 4C), indicating that individuals do not carry consistent bilingual- or monolingual-typical anatomy across regions, even in regions specifically selected because they showed differences at the group level.

**Figure 4.**
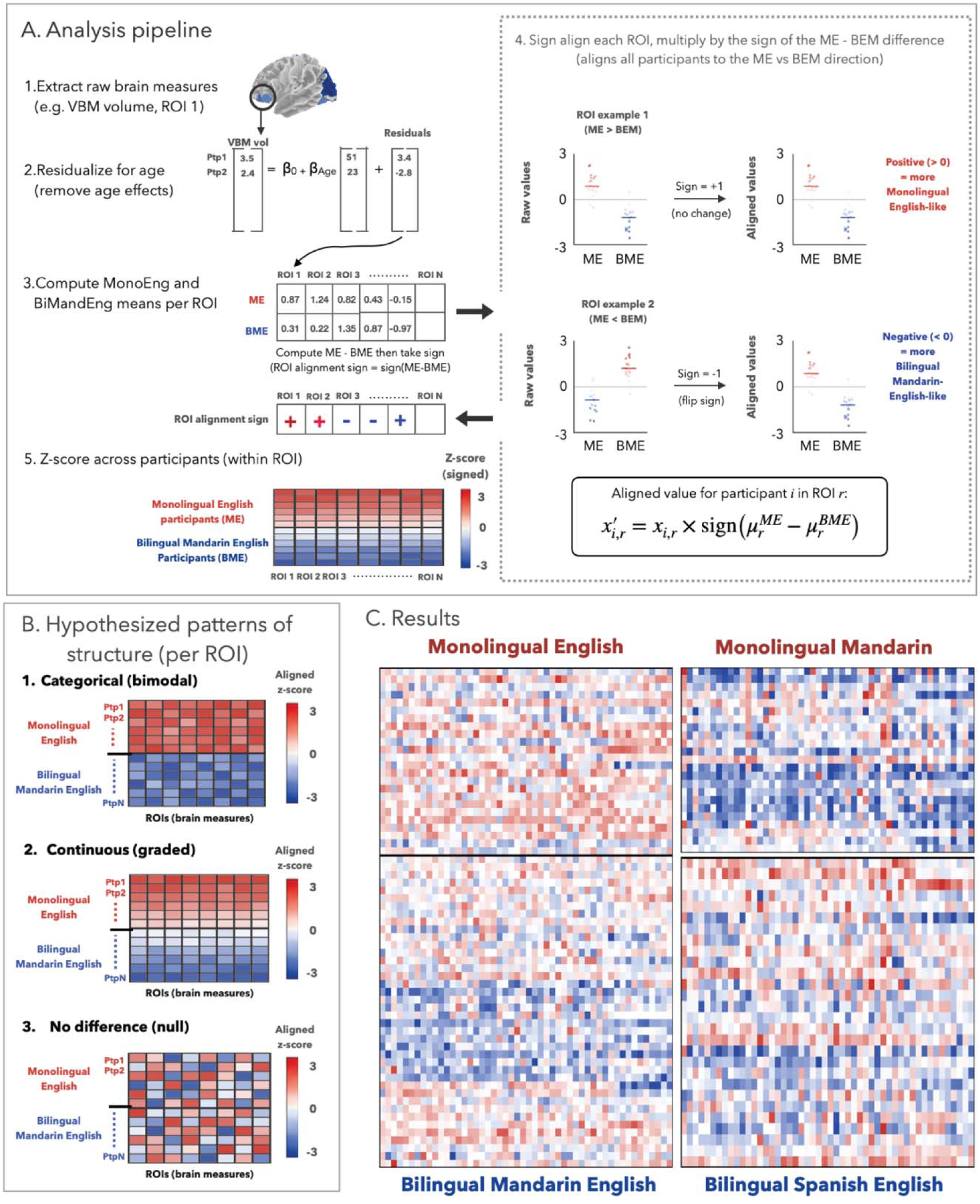
Individual brains organize by language background, not bilingual status. a, Construction of single-subject profiles. For each of the 42 candidate regions identified in Fig. 1a (40 VBM, 2 SBM), each participant’s value was residualized on age, z-scored across participants, and sign-aligned so that positive values indicate the English-monolingual direction of the group difference and negative values the Mandarin–English-bilingual direction. b, Patterns expected if bilingual status structures anatomy categorically, continuously, or not at all. c, Observed profiles. Rows are participants, columns are regions. Left column: the two groups used to select regions; their separation is guaranteed by selection and is shown for reference only. Right column: the two groups not used for selection. Mandarin monolinguals (top right) lie closer to the Mandarin–English bilingual profile than to the English-monolingual profile (paired t(22) = 5.62, p < .001); Spanish–English bilinguals (bottom right) are not reliably closer to either (t(27) = 1.58, p = .13).

To move beyond visualization, we quantified where each individual falls relative to the group profiles. For each Mandarin monolingual, we computed the Euclidean distance between their regional vector and the mean profiles of the English-monolingual and English–Mandarin-bilingual groups. If brain structure tracked bilingual status, Mandarin monolinguals, being monolingual, should sit closer to English monolinguals. Instead, they were significantly closer to Mandarin–English bilinguals than to English monolinguals (t(22) = 5.615, p < 0.001). Brain structure grouped individuals by shared language background, Mandarin speakers with Mandarin speakers, irrespective of whether they were monolingual or bilingual. Applying the same analysis to Spanish–English bilinguals, they were not reliably closer to either English monolinguals or Mandarin–English bilinguals (t(27) = 1.583, p = 0.125), consistent with the absence of a stable monolingual-versus-bilingual organization.

### Continuous measures of bilingual experience do not predict brain structure

The analyses above treat bilingualism as categorical. Because bilingual experience is graded, we repeated the three-stage procedure with a composite multilingualism index in place of group membership. The index ranges from 0 for monolingualism to 1 for native-like proficiency in multiple languages^21^, so a region can relate to degree of bilingualism without distinguishing the groups on average statistically. No region correlated to the multilingualism index after FDR correction at stage 1. We therefore took as candidates all regions differing at uncorrected *p* < .05. These candidates did not generalize under either the primary seeding (Figs. 5, 6) or the ancestry-matched seeding (Supplementary Figs. 3, 4).

**Figure 5.**
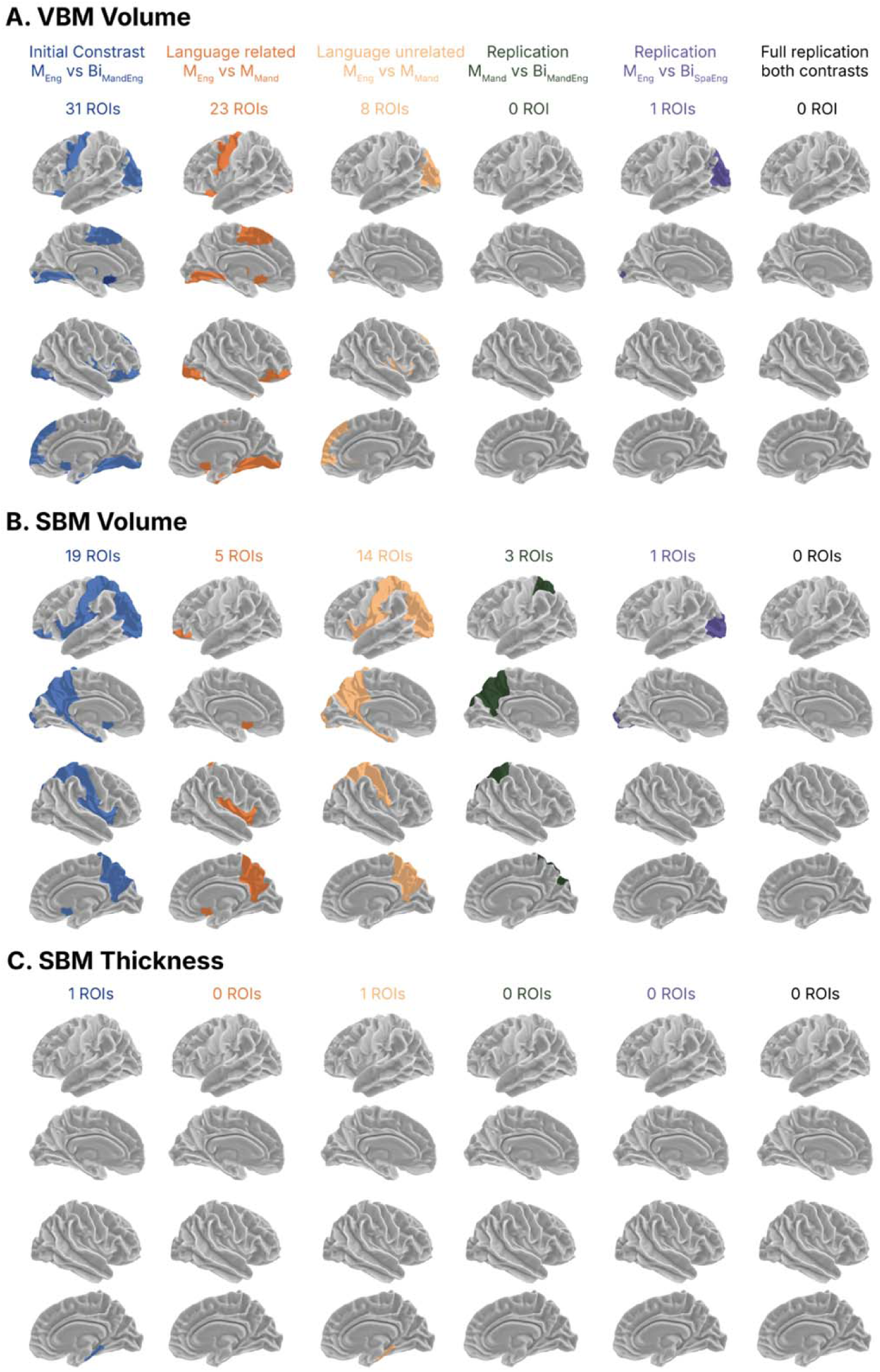
Graded multilingualism does not predict structure across populations. Three-stage test with a continuous predictor: the composite multilingualism index^21^, ranging from 0 (monolingual) to 1 (native-like proficiency in multiple languages), replaces categorical group membership at every stage. Stage 1: regions whose volume or thickness relates to the index within English monolinguals and Mandarin–English bilinguals combined (n = 64), OLS with age as covariate; no region survived FDR correction, so candidates were taken at uncorrected p < .05. Stage 2: candidates reproduced within the two monolingual groups (n = 47) were removed (BF_SA < 1/3). Stage 3: replication within Mandarin monolinguals plus Mandarin–English bilinguals (n = 63) and within English monolinguals plus Spanish–English bilinguals (n = 52). Columns as in the categorical analyses. a, VBM gray matter volume. b, SBM gray and white matter volume. c, SBM cortical thickness. No region replicated in both contrasts.

**Figure 6.**
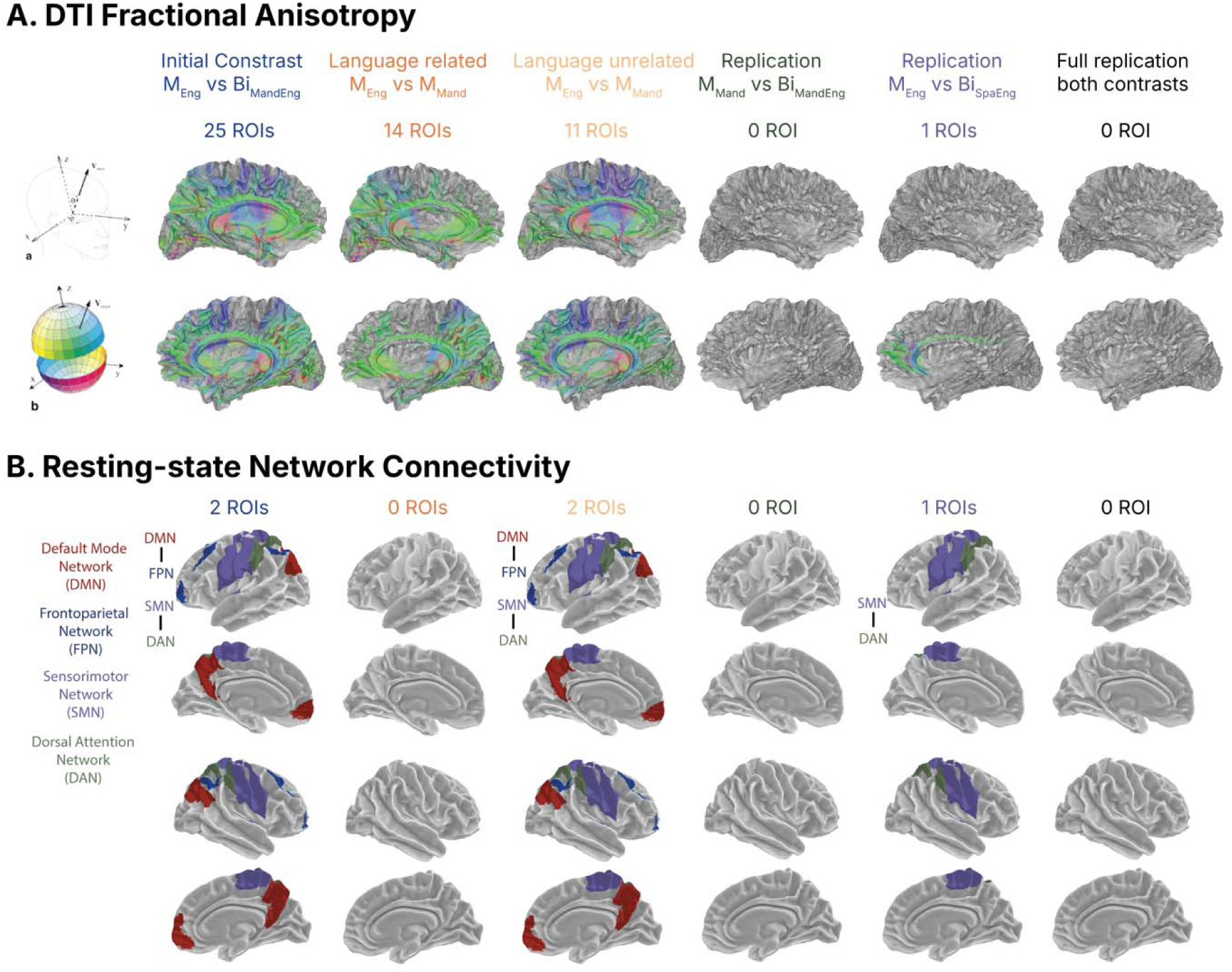
Graded multilingualism does not predict white matter or connectivity across populations. Three-stage test with the multilingualism index as continuous predictor, as described for the structural measures: candidates at uncorrected p < .05 within English monolinguals and Mandarin–English bilinguals (n = 64); removal of candidates reproduced within the two monolingual groups (n = 47; BF_SA < 1/3); replication within the two remaining pairings (n = 63 and 52). a, Fractional anisotropy in 76 white-matter regions; tracts shown for one example participant, illustrative only. b, Network-to-network resting-state connectivity (28 pairs). No measure replicated in both contrasts.

Some current models attribute structural change to continuous dimensions of experience (i.e., age of acquisition, proficiency, immersion, and extent of use) rather than to bilingualism as such. We therefore tested each dimension directly, regressing every regional measure on each predictor, entered individually, with age as a covariate. Before running these analyses, we made sure that the pairwise collinearity among predictors was low (all variance inflation factors < 5). We ran these analyses at two scopes. Across the full sample of 115 participants, each predictor spans its widest range and the analysis has the highest power available in these data, though at the cost of the replication structure the preceding analyses impose. Because the studies that report these effects often sample bilinguals alone, and the models they motivate make their predictions within bilinguals, we also restricted the analysis to the 87 who reported knowledge of a second language, matching the scope on which those claims rest. No dimension predicted any imaging measure after correction at either scope (all q > .05).

Given that several of the most robust experience effects reported in the literature are non-linear, notably a curvilinear restructuring of the caudate nucleus with increasing bilingual experience, we additionally fitted generalized additive models with smooth terms (thin-plate splines, *k* = 10)^12^ for each dimension in the regions where such effects have been described (subcortical: caudate, putamen, thalamus, pallidum, accumbens, and hippocampus; cortical: inferior frontal, middle frontal, angular and middle temporal gyri). None survived correction in these regions, thus the experience-dependent effects on which current models rest were also not reproduced in our sample. These results indicate that the graded dimensions of bilingual experience emphasized by current models do not, on their own, predict structural variation in this sample, whether modeled linearly or non-linearly.

## Discussion

Across four language groups, five imaging measures, univariate and multivariate analyses using both categorical and continuous predictors, we found no structural or resting-state functional signature of bilingualism that generalized across monolingual and bilingual populations. Two conclusions follow. First, differences between monolinguals and bilinguals that are robust within a single comparison do not survive replication across groups differing in language and background; they are explained by the specific populations compared rather than by bilingual status. Second, the anatomical structure that does exist organizes individuals by population background rather than by bilingual status: Mandarin–English bilinguals resembled Mandarin monolinguals more than English monolinguals, so that the two groups sharing a Mandarin-speaking background, together with its correlated ancestry and developmental factors, patterned together, irrespective of whether they were monolingual or bilingual. Notably, this cannot be a matter of a shared language knowledge, since the bilinguals spoke English yet did not resemble the English monolinguals; what aligns them with the Mandarin monolinguals is what those two groups share and the English monolinguals lack: a first language, and with a common background.

These results were not obtainable from previous designs. A recent and influential body of work has related brain structure to more specific measures of bilingual experience, reporting experience-dependent and often non-linear effects, most prominently expansion-renormalization trajectories in the caudate nucleus and related subcortical structures^12–14^. This work reframed the question productively, moving from categorical group contrasts toward continuous, experience-based accounts of neuroplasticity, as well as exploring more complex effects beyond a linear relationship. Yet every such study either pooled bilinguals of unspecified language pairs or characterized a single bilingual population, and in neither case can an effect of bilingualism be separated from an effect of the particular languages and speakers sampled: an experience-graded relationship observed in one bilingual group is equally consistent with a consequence of bilingualism and with a consequence of the language or population in which that experience was acquired. By holding bilingual status fixed while varying language and background, and testing whether any effect recurs across two typologically and demographically distinct bilingual groups, the present design separates these possibilities directly. What has been attributed to bilingualism tracks the populations being compared.

This reframing clarifies where the observed anatomical differences originate. We do not claim, and our data do not require, that speaking a particular language causes large-scale structural change. The two monolingual populations differ in many correlated respects (e.g., ancestry, developmental environment, education, and language) and cross-sectional differences between them cannot be assigned to any single cause. What the design establishes is narrower and more robust: whatever produces these population differences is the same thing that produces the apparent monolingual–bilingual differences, because the latter disappear once the former are accounted for and do not reappear in an independent bilingual population. Language-specific experience, for instance the demands of lexical tone or of a character-based orthography, is one plausible contributor among several, and adjudicating its specific role lies beyond what a cross-sectional design can do. The central conclusion does not depend on resolving it: the differences are a property of the specific experiences of the populations, not of bilingualism.

Our findings bear directly on current models of bilingual neuroplasticity^6,18–20^. These frameworks propose that bilingual experience drives graded, experience-modulated, and sometimes non-linear structural change in regions supporting language and cognitive control. We tested these predictions by modeling brain structure as a continuous function of each experiential dimension the models emphasize (i.e., AoA, proficiency, immersion, and language use) across the full sample, and we tested explicitly for non-linear effects in the specific subcortical and cortical regions where they have been most robustly reported (i.e., caudate nucleus, putamen, thalamus, pallidum, accumbens, and hippocampus, as well as inferior frontal, middle frontal, angular and middle temporal gyri)^12,13,16,17^. No linear or non-linear relationship generalized or survived correction. Importantly, the core claim of these models is not that experience-structure relationships exist within a given sample, but that bilingual experience shapes brain structure, a claim that requires such relationships to hold beyond any single population. In our data they did not. Our results therefore do not exclude experience-dependent plasticity in principle; they indicate that the specific structural effects on which these models currently rest do not generalize across monolingual and bilingual populations, and are consistent with the possibility that they reflect features of the particular samples in which they were observed.

This interpretation aligns with a broader recognition, voiced within the field itself, that bilingual and monolingual samples are frequently underspecified and heterogeneous^22^, and that this heterogeneity has undermined the reproducibility of structural findings. Where that heterogeneity has generally been treated as a nuisance to be minimized through larger samples and standardized measures, our results suggest it may be substantive: if the anatomical differences observed in bilingual samples are driven by the specific populations sampled, then no degree of methodological standardization will render them consistent, because there is no population-general effect to recover. The variability is not obscuring the signal; on this account, it is the signal.

Several limitations bound these conclusions. First, two bilingual groups, however distinct, are not all bilinguals; we cannot exclude structural effects specific to particular bilingual experiences we did not sample. It might be objected that this is precisely what the field now assumes, that structural effects are experience-specific rather than universal, and that our null therefore confirms the prevailing view rather than challenging it. This objection conflates two distinct claims. Current models hold that bilingual experience drives structural change through general principles of experience-dependent plasticity: the same relationship between experience and structure (for instance, the expansion-renormalization trajectory of the caudate) is expected to hold across bilinguals, with individuals differing only in where they fall along it^13,19^. This is a generalizable claim about a population-invariant function, and it is the claim our continuous and non-linear analyses tested directly and did not support: the experiential dimensions the models specify did not predict structure, in the regions and functional forms the models predict, across a sample spanning the experiential range. The alternative, that experience-structure relationships are idiosyncratic to each language and population, with no function that holds across bilinguals, is not a defense of these models but a restatement of our own conclusion, and one those models cannot accommodate without surrendering the population-invariant function they derive from general plasticity principles. Our design is, to our knowledge, the first to separate these possibilities, that make identical predictions within any single monolingual or bilingual population and diverge only across populations. Our results falsify the generalizable form of the bilingual experience-based account. By construction, they cannot rule out effects confined to specific populations and bilingual experience we did not sample, but any such effect, being population-specific, would itself confirm that bilingualism carries no population-general structural signature.

Taken together, these findings indicate that bilingualism per se does not impose a consistent, generalizable signature on brain structure, and that differences previously attributed to it reflect the specific languages and populations from which bilingual and monolingual samples are drawn. The broader lesson concerns what is worth looking for. Any difference between a monolingual and a bilingual group carries the signature of the populations compared, and no analysis of a single comparison, however richly it models experience, can remove it. Where such differences recur across populations, they do so along lines of language and background, not bilingual status. The productive question is therefore not whether bilingualism reshapes the brain, but how specific linguistic experience does.

## Methods

### Participants

We scanned 115 healthy, right-handed adults (68 female; M_age_ = 25.8, SD = 8.23, range 18–60) in four language groups: English monolinguals (n = 24), Mandarin monolinguals (n = 23), English–Mandarin bilinguals (n = 40), and English–Spanish bilinguals (n = 28). Diffusion data could not be successfully extracted for one English–Mandarin bilingual and connectivity data for another participant, so the final samples are n = 114 for each of those two analyses. All participants reported normal or corrected-to-normal vision and no history of neurological or language disorders, gave written informed consent, and were compensated. The study was approved by the New York University Institutional Review Board (IRB-FY2023-7383). Demographic and language-background characteristics for each group are reported in Table 1. Language background was assessed with a modified Language History Questionnaire^23^, which we selected because it documents language knowledge, acquisition, exposure, and usage across the lifespan in a single instrument. The questionnaire was administered in English, except to Mandarin monolinguals, who completed it in Mandarin with a bilingual research assistant. Proficiency was computed as the mean of self-rated reading, writing, speaking, and listening ability (7-point scale) per language. Because participants differ, both individually and across cultural backgrounds, in how they use the range of a Likert scale, each rating was expressed relative to the participant’s rating of their own most proficient language, so that proficiency reflects within-participant relative standing rather than absolute scale use. Age of acquisition (AoA) was calculated as the mean of the same four modalities. For a participant’s first-acquired language, AoA was set to 0, because participants varied in whether they reported exposure from birth or the age at which they began to speak. Usage was computed as the mean, across the same four modalities, of the self-reported proportion of time each language was used, averaged across the lifespan. Participants reported the usage in 6 year intervals until 30 and one measure of 30 and after. Immersion was calculated as the proportion of years a participant lived in a country where the language holds official status. Given the increase in accounts that predict neural consequences of bilingualism as a function of degree, we additionally computed a composite multilingualism index^21^. The index is built from self-rated proficiency and age of acquisition and weights each language by r^(rank−1), with r = 3/4, encoding the assumption that the first additional language introduces qualitatively new demands that later ones intensify rather than reintroduce. Importantly, age of acquisition isn’t included linearly, the index scales proficiency by a logistic function, parameterized from the learning-rate estimates of Hartshorne et al.^24^ so that attainment potential is flat for acquisition before roughly age 10 and asymptotes at approximately 80% of maximum for acquisition after 18. This captures the fact that the consequence of later acquisition is not a uniform decrement but a ceiling that lowers over a bounded developmental window, and it means that the index expresses the maximum attainment a given acquisition history permits, with each individual’s realized position within that bound carried by their proficiency rating. In all, then, the multilingualism score places each participant on a continuum from 0 for a perfect monolingual to 1 for a hypothetical perfect polyglot, with position along it determined jointly by how many languages are known, how well, and when each was acquired.

**Table 1.**
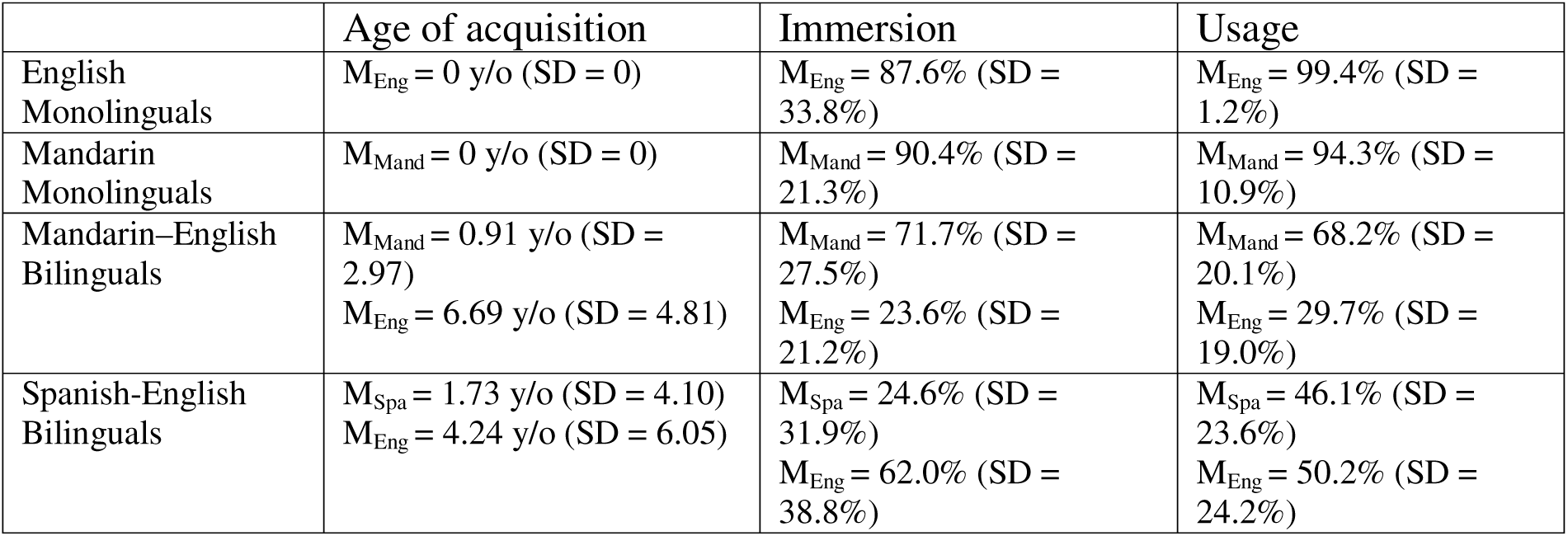
Mean and standard deviation of language experience measures for each language group.

|  | Age of acquisition | Immersion | Usage |
|---|---|---|---|
| English Monolinguals | M<sub>Eng</sub> = 0 y/o (SD = 0) | M<sub>Eng</sub> = 87.6% (SD = 33.8%) | M<sub>Eng</sub> = 99.4% (SD = 1.2%) |
| Mandarin Monolinguals | M<sub>Mand</sub> = 0 y/o (SD = 0) | M<sub>Mand</sub> = 90.4% (SD = 21.3%) | M<sub>Mand</sub> = 94.3% (SD = 10.9%) |
| Mandarin–English Bilinguals | M<sub>Mand</sub> = 0.91 y/o (SD = 2.97)<br>M<sub>Eng</sub> = 6.69 y/o (SD = 4.81) | M<sub>Mand</sub> = 71.7% (SD = 27.5%)<br>M<sub>Eng</sub> = 23.6% (SD = 21.2%) | M<sub>Mand</sub> = 68.2% (SD = 20.1%)<br>M<sub>Eng</sub> = 29.7% (SD = 19.0%) |
| Spanish-English Bilinguals | M<sub>Spa</sub> = 1.73 y/o (SD = 4.10)<br>M<sub>Eng</sub> = 4.24 y/o (SD = 6.05) | M<sub>Spa</sub> = 24.6% (SD = 31.9%)<br>M<sub>Eng</sub> = 62.0% (SD = 38.8%) | M<sub>Spa</sub> = 46.1% (SD = 23.6%)<br>M<sub>Eng</sub> = 50.2% (SD = 24.2%) |

For the present study, participants were classified as monolingual if they reported no more than low proficiency in any language other than their native one (≤ 3/7), received a multilingualism score of 0.1 or lower, and reported using any other language less than 10% of the time. Participants were classified as bilingual if they reported proficiency above 3/7 in both languages of the relevant pair, received a multilingualism score of 0.15 or higher, and reported using each language at least 10% of the time. Because these criteria classify participants by whether they can use a language rather than by whether they have ever been exposed to one, they admit limited second-language knowledge among the monolingual groups: 8 Mandarin monolinguals reported some English and 11 English monolinguals some knowledge of another language (though all at or below 3/7). Although these participants remain functionally monolingual, allowing this knowledge makes the groups more similar, and raises the worry that we may find no effect because the groups were not different enough. To address this, we repeated all analyses reported below on the two extremes of the multilingualism distribution: the 28 strict monolinguals who reported no language knowledge other than their native one, and the 28 participants with the highest multilingualism scores (at or above the 0.25 that corresponds to a perfectly balanced bilingual).

The four groups differed by design not only in bilingual status but in language and population background, and these differences are central to the study’s logic rather than incidental to it. English monolinguals were born in the United States and had resided in English-speaking countries for almost their entire lives. Mandarin monolinguals were born in China and were tested in Mandarin. They were all recent arrivals to the United States (M_years-in-US_ = 0.05, SD = 0.08) residing in a nearly exclusively Mandarin-speaking community of New York City, so their language environment at the time of scanning was effectively monolingual despite their location. English–Mandarin bilinguals were proficient in English and Mandarin (M_Ability_Eng_ = 5.8; M_Ability_Mand_ = 6.8); and English-Spanish bilinguals in English and Spanish (M_Ability_Eng_ = 6.8; M_Ability_Spa_ = 6.5), all on a 7-point scale. The two bilingual groups differ from one another in the typological distance of their two languages, and in ancestry and developmental background, and therefore constitute two independent bilingual populations. Any effect attributable to bilingualism itself, rather than to the particular languages spoken or to the demographic characteristics that co-vary with speaking them, must therefore be present in both (see General Analytic Approach). The same logic applies to the two monolingual groups, which provide independent baselines and allow effects of language background to be distinguished from effects of monolingualism. Age of acquisition, immersion, and language usage measures for all groups are reported in Table 1.

### Data acquisition

We acquired structural, resting-state functional, and diffusion-weighted images on a 3T Siemens Prisma scanner with a 64-channel head coil at the NYU Center for Brain Imaging. All participants were scanned on the same scanner with an identical protocol. Sequences were acquired in the following order: T1, resting state (with corresponding field maps), and diffusion (with corresponding field maps). T1-weighted (MPRAGE) images comprised 240 sagittal slices at 0.9 mm isotropic resolution (TR 2300 ms; TE 2.32 ms, TI 900 ms; flip angle 8°; FOV 230 mm). Functional volumes used a spin-echo EPI sequence (64 slices, 2 mm isotropic; TR 1300 ms; TE 35 ms; flip angle 62°; FOV 208 mm; multiband factor 4) while participants viewed a fixation cross for ∼7 min (316 volumes). Spin-echo field maps corrected EPI distortions (64 slices, 2 mm isotropic; TR 6831 ms; TE 63.4 ms; flip angle 90°). Diffusion-weighted images comprised 137 volumes at b=1500 s/mm² (spin-echo EPI, 81 slices, 1.5 mm isotropic; TR 4150 ms; TE 85.2 ms; flip angle 90°; multiband factor 3), with two additional non-diffusion-weighted volumes in opposing phase-encoding directions for distortion correction.

### MRI preprocessing

For each participant we extracted five task-independent measures: gray matter volume from voxel-based morphometry (VBM), gray and white matter volume, and cortical thickness from surface-based morphometry (SBM), white matter fractional anisotropy (FA) from diffusion imaging, and resting-state functional connectivity. We included both volumetric and surface-based estimates of gray matter because the two methods are differently sensitive to the same underlying anatomy (VBM to voxel-wise density after spatial normalization, SBM to geometry estimated in native space) so that no effect resulted from an artifact of a single processing pipeline. For volumetric measures we corrected for total intracranial volume (ICV) using the power-proportion method^25^, which applies a region-specific scaling exponent to account for the non-linear relationship between ICV and regional volume. We chose this over linear correction because linear scaling systematically over- or under-corrects regions whose volume scales non-proportionally with head size, and because the groups compared here may differ in head size on average, such that residual ICV-related variance would be confounded with group membership. Thus, this procedure provided more accurate normalization across participants.

#### VBM

T1-weighted images were preprocessed with CAT12 in SPM12: normalized to MNI space, segmented into gray matter, white matter, and CSF with modulation for volume changes, and parcellated into 166 AAL3 regions. The power-proportion ICV correction described above was applied to these modulated volumes. We removed 13 subcortical regions with null values (bilateral reuniens nucleus of the thalamus, locus coeruleus, ventral tegmental area, substantia nigra pars compacta and reticulata, and red nucleus, and the midline median raphe), because these structures fall below the reliable resolution of the parcellation at this voxel size and returned no usable estimates. This left 153 analyzable regions.

#### SBM

T1-weighted images were preprocessed with fMRIPrep and reconstructed with FreeSurfer, yielding white and pial surfaces, cortical thickness, and curvature. We extracted volumes for 68 cortical gray matter, 68 cortical white matter, and 29 subcortical regions (165 total), and cortical thickness for 68 regions, using the FreeSurfer parcellation.

#### Connectivity

Resting-state images were preprocessed with fMRIPrep (head-motion, slice-timing, fieldmap correction; coregistration to T1 and MNI), then processed in the CONN toolbox: 8 mm FWHM Gaussian smoothing, denoising with first-level covariates including realignment (6 movement parameters), framewise displacement, and scrubbing (for motion outliers with the default criterion of FD > 0.5 mm or global signal change > 1.5 SD, with one-volume extension), and with default [0.008 0.09] Hz band-pass filtering. We computed the averaged within- and between-network connectivity across the seven CONN cortical networks (28 network-to-network values), rather than analyzing edges individually, because network-level averaging reduces the multiple-comparison burden and because the hypotheses at issue concern the organization of large-scale systems rather than the strength of specific connections.

#### FA

Diffusion images were preprocessed with the FSL pipeline (distortion, eddy-current, and motion correction; tensor fitting). FA was averaged within 76 white matter ROIs derived from the FreeSurfer white matter parcellation (wmparc), transformed into each participant’s diffusion-native space via bbregister and nearest-neighbor interpolation.

### Analytic approach

The central inferential problem in this literature is that bilingual and monolingual groups differ not only in bilingual status but in the specific languages spoken and the populations sampled. Any anatomical difference between a monolingual and a bilingual group is therefore ambiguous between an effect of bilingualism and an effect of the population from which the bilingual sample is drawn. Our design resolves this ambiguity through generalization: an effect qualifies as a signature of bilingualism only if it holds across bilingual populations that share bilingual status but differ in language and background.

We emphasize that this approach does not assume that populations of the same type are identical. Two groups of monolinguals plainly differ in ancestry, environment, and the language they speak, as do two groups of bilinguals. Our design uses this variation to test the claim. If bilingualism constitutes a genuine neuroanatomical category or continuum, then despite such variation it should carry specific, testable commitments: differences between monolinguals and bilinguals should recur when either the monolingual or the bilingual group is replaced by a different population of the same type, and should not be reproduced by comparing two populations of the *same* status to each other. An effect that instead reflects the particular languages or populations sampled will violate these commitments. The comparison between the two monolingual groups is therefore not a nuisance to be controlled but an essential measurement: it estimates the anatomical differences attributable to population background, against which candidate bilingualism effects are evaluated.

Concretely, for each imaging measure we applied a three-stage procedure. (1) Identify candidate regions: we compared a monolingual and a bilingual group to identify regions of interest (ROIs) differing between them, using ordinary-least-squares (OLS) regression with age as a covariate and FDR correction at q < .05 across the ROIs of that measure. We refer to the effect in these regions as the original effect. (2) Remove background-related regions: for each candidate region, we asked whether the effect is reproduced when the two monolingual groups are compared to each other. Because regions are discarded at this stage, we required positive evidence that the effect is background-driven and matches the original effect size: using replication Bayes factors (see Bayesian evidence for the success and failure of replication), we removed only those regions in which the monolingual contrast successfully replicated the original effect, since these reflect population or language background rather than bilingual status. We retained regions for which the evidence favored non-replication or was inconclusive. (3) Test generalization: for each remaining region we computed replication Bayes factors for the monolingual–bilingual contrasts not used in stage 1, replacing the monolingual group (Mandarin monolinguals vs Mandarin–English bilinguals) and replacing the bilingual group (English monolinguals vs Spanish–English bilinguals), and classified each region as showing successful replication, failed replication, or inconclusive evidence. Because both success and failure are evaluated as positive claims, a region can fail to generalize either because the evidence favors the null or because the data are uninformative, and we distinguish these throughout rather than collapsing them. Only regions for which the evidence supports replication in every contrast can be attributed to bilingualism; the same logic would apply to any surviving region compared across the two bilingual groups, but none survived.

To ensure that conclusions did not depend on which groups seeded the procedure, we ran it under two seedings. In the primary seeding, candidate regions were defined from English monolinguals versus Mandarin–English bilinguals. In an ancestry- and first-language-matched seeding, candidate regions were defined from Mandarin monolinguals versus Mandarin–English bilinguals (i.e., two groups sharing ancestry and first language), which isolates bilingualism from population background at the outset.

| **Stage** | **Purpose** | **Primary seeding** | **Ancestry-matched seeding** |
|---|---|---|---|
| 1 | Identify candidates | English monolingual vs Mandarin–English bilingual | Mandarin monolingual vs Mandarin–English bilingual |
| 2 | Remove background | English monolingual vs Mandarin monolingual | English monolingual vs Mandarin monolingual |
| 3 | Test generalization | Mandarin monolingual vs Mandarin–English bilingual; English monolingual vs Spanish–English bilingual | English monolingual vs Mandarin–English bilingual; English monolingual vs Spanish–English bilingual |

### Statistical models

We fit OLS regressions relating each regional brain measure to bilingualism, with age as a nuisance covariate. Bilingualism was coded categorically (monolingual vs. bilingual) and, separately, continuously using a composite multilingualism index^21^ ranging from 0 (monolingual) to 1 (native-like proficiency in multiple languages). The regression analyses were run for different combinations of monolingual and bilingual groups (English monolinguals versus Mandarin-English bilinguals, Mandarin monolinguals versus Mandarin-English bilinguals, English monolinguals versus Spanish-English bilinguals). To quantify the effect size of language background difference in stage 2, we further ran regression analysis between English monolinguals and Mandarin monolinguals with a categorical coding. We computed p-values corrected for multiple comparisons across ROIs within each measure and model using the Benjamini–Hochberg false-discovery-rate procedure (153 VBM volume, 165 SBM volume, 68 SBM thickness, 76 FA, 28 network-to-network connectivity).

### Bayesian evidence for the success and failure of replication

Our central claims concern the absence of effects, thus we evaluated stages 2 and 3 with Bayesian model comparison rather than with significance testing. A replication Bayes factor^26^ can provide positive evidence for successful replication and for its failure, which a non-significant *p*-value cannot.

For each ROI we computed a replication Bayes factor, BFr, comparing a skeptic model in which the effect size in the replication comparison is zero against an advocate model in which it resembles the effect identified in stage 1 (the original effect). Values below 1 favor the advocate model and therefore replication. We classified evidence as supporting replication (BFr < 1/3), supporting failure to replicate (BFr > 3), or inconclusive (1/3 ≤ BFr ≤ 3).

At stage 2, we removed regions in which the monolingual contrast (English monolinguals vs. Mandarin monolinguals) successfully replicated the original effect, since in those regions the stage-1 difference is fully accounted for by language and population background. At stage 3, we computed a replication Bayes factor for each monolingual–bilingual comparison not used in stage 1. This identifies regions whose effects generalize across different monolingual and bilingual populations and regions where the evidence either positively favors failure to generalize or is inconclusive, indicating that the stage-1 effect was specific to the groups that defined it.

### Regression analyses for language background measures

To determine whether specific dimensions of language experience contribute to anatomical variations, we fit OLS regression models relating each regional brain measure with language background metrics and age as a nuisance covariate. Unlike the staged procedure above, these analyses involve no candidate-selection step: every region is tested in every participant, so the models are conducted on the full sample and carry the widest range available on each predictor. They also test current models of bilingual neuroplasticity on the terms those models propose, with different dimensions of bilingual experience and both linear and non-linear models.

We selected four metrics capturing different aspects of language experience: proficiency (self-rated ability), AoA, immersion (proportion of years residing in a country where the language holds official status), as well as language usage. We calculated the measures for each participant’s L2, ranked by their self-rated ability, and if equal, their AoA. Participants reporting no second language were assigned a proficiency measure of 0, an AoA of their current age, an immersion measure of 0, and a usage measure of 0, these being the limiting values of each scale under no L2 exposure. The four metrics were not redundant with one another: adding each measure to a model already containing one other measure yielded variance inflation factors below the conventional threshold of 5 for all possible pairs of measures. We fit each metric in a separate model and corrected across ROIs within each measure using FDR. We ran the analyses twice: first on all 115 participants, and then on the 87 participants who reported some knowledge of an L2, to confirm that the result did not depend on the values imputed for participants with no L2. The 87 included participants from the monolingual groups with low L2 proficiency, so that the subset spanned a wide range of L2 experience.

In order to test the non-linear relationships reported in the recent literature^12–14,16,17^, we fitted generalized additive models (GAMs) relating each anatomical measure to language experience. Following DeLuca et al.^12^, each model included smooth terms for the four language-experience metrics above and for age (thin-plate regression splines, k = 10), with sex entered as a random effect. We fitted a further set of GAMs with the composite multilingualism index in place of the four metrics, specified identically. Beyond FDR correction across all ROIs, we also tested the pre-specified regions where such effects have been reported (subcortical: caudate, putamen, thalamus, pallidum, accumbens, hippocampus; cortical: inferior frontal, middle frontal, angular, and middle temporal gyri); restricting the family to these regions reduces the multiple-comparison burden and so provides a more sensitive test of the effects previously reported.

### Single-subject pattern analysis

To test whether bilingual status structures brain anatomy at the individual level, we examined single-subject profiles across the 42 regions identified in the candidate-defining contrast (40 VBM volume, 2 SBM volume). For each participant and region, we took the residual from an OLS model fit across the full sample with age as the only predictor, z-scored these residuals across participants within each region, and sign-aligned each region to the direction of the defining group difference, so that a coherent categorical structure would appear as a block of same-signed values separating the groups. Because the candidate regions were selected from the English-monolingual versus Mandarin–English-bilingual contrast, their separation in those two groups is guaranteed; we therefore visualized the profiles of the two groups not used in selection (Mandarin monolinguals and Spanish–English bilinguals), so that any structure observed would reflect generalization rather than selection.

To quantify individual group membership, we computed, for each Mandarin monolingual, the Euclidean distance between their regional vector and the mean vectors of the English monolingual and Mandarin–English bilingual groups, and tested with a paired t-test whether they were closer to one group than the other. The same test was applied to Spanish–English bilinguals.

### Software

MRI processing software versions: CAT: 12.8.2 in SPM12: r7771, fMRIPrep: 23.0.2, FreeSurfer: 7.3.2, FSL: 6.0.2, and CONN: 22.a.

Regression analyses were conducted in Python using the statsmodels package and Bayes Factor analyses were conducted in R using the BayesFactor package. GAM models were fitted in R using the mgcv package.

## Data Availability

The Institutional Review Board of New York University (IRB-FY2023-7383) approved all consent procedures. Data, analysis scripts, and materials will be publicly accessible on OpenNeuro. For more details, see Supplementary Information. Source data for all figures will be provided with this paper.

## Code availability

All analysis code, including preprocessing scripts, the three-stage replication procedure, replication Bayes factor computation, and figure generation, will be made available upon publication.

## Acknowledgements

This research was supported by NYU MEGA Seed award, NIH grant R00DC019973 and NSF grant 2446452 to EBE.

## Author contributions

EBE designed research; XJC and MS performed research and analyzed the data; EBE, XJC and MS wrote the paper.

