## Supplementary Information for "Differences attributed to bilingualism track population background, not bilingual status"

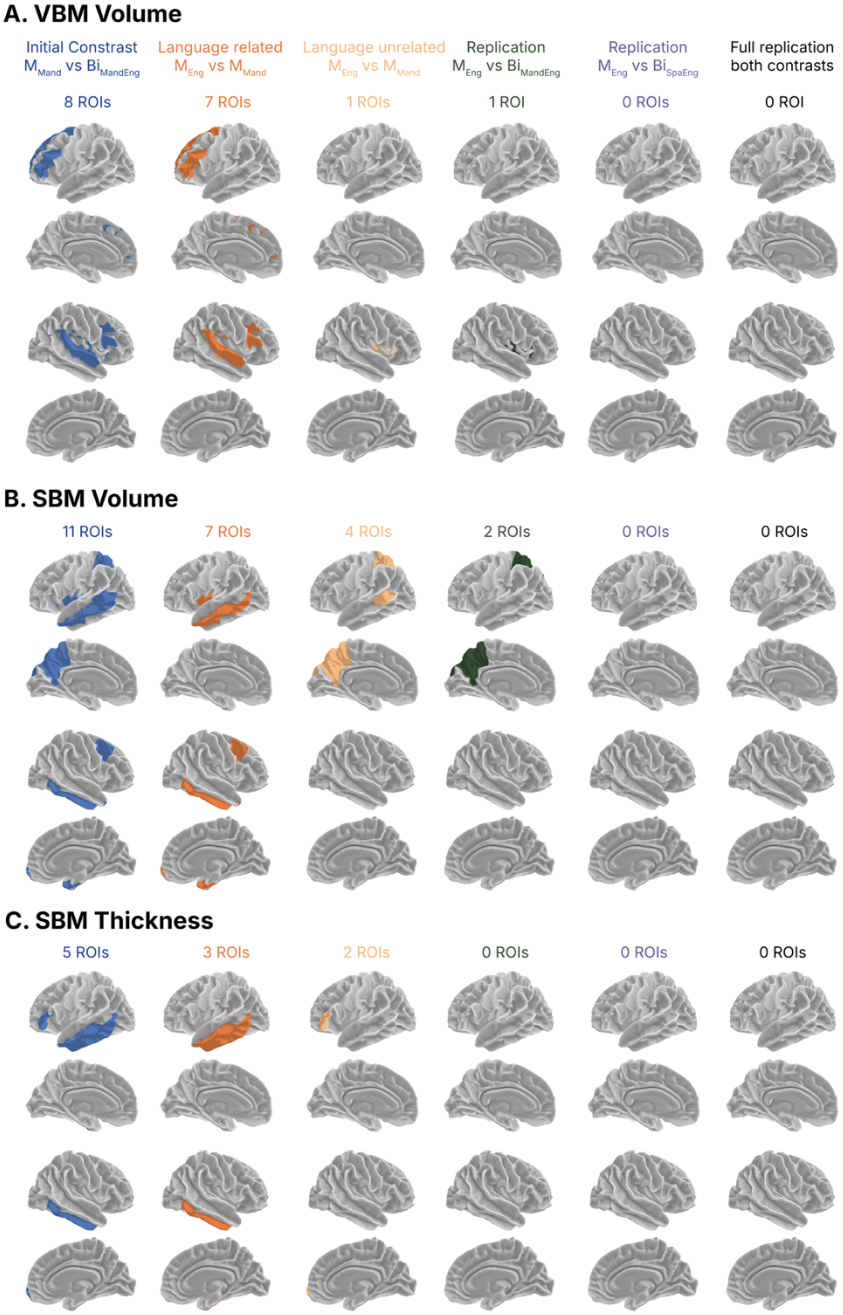


***Supplementary Figure 1. Ancestry-matched seeding: no structural region generalizes across populations.*** *Three-stage test for a generalizable effect of bilingualism, seeded from a contrast matched on ancestry and first language. Stage 1: candidate regions differing between Mandarin monolinguals and Mandarin–English bilinguals, OLS with age as covariate. No region survived FDR correction in any measure, so candidates were taken at uncorrected $p < .05$. Stage 2: candidates in which the same difference was reproduced between English and Mandarin monolinguals were removed as attributable to population background (replication Bayes factor $BF\_SA < 1/3$), the remainder were retained. Stage 3: retained regions were tested for replication in two contrasts not used for selection: English monolinguals vs Mandarin–English bilinguals, and English monolinguals vs Spanish–English bilinguals, with $BF\_SA < 1/3$ counted as successful replication. Columns, left to right: stage-1 candidates; removed at stage 2; retained; replication in the first contrast; replication in the second contrast; regions replicating in both. Colored regions meet that column’s criterion. a, VBM gray matter volume (8 of 153 AAL3 regions at stage 1). b, SBM gray and white matter volume (11 of 165 FreeSurfer regions). c, SBM cortical thickness (5 of 68 regions). No region replicated in both contrasts.*

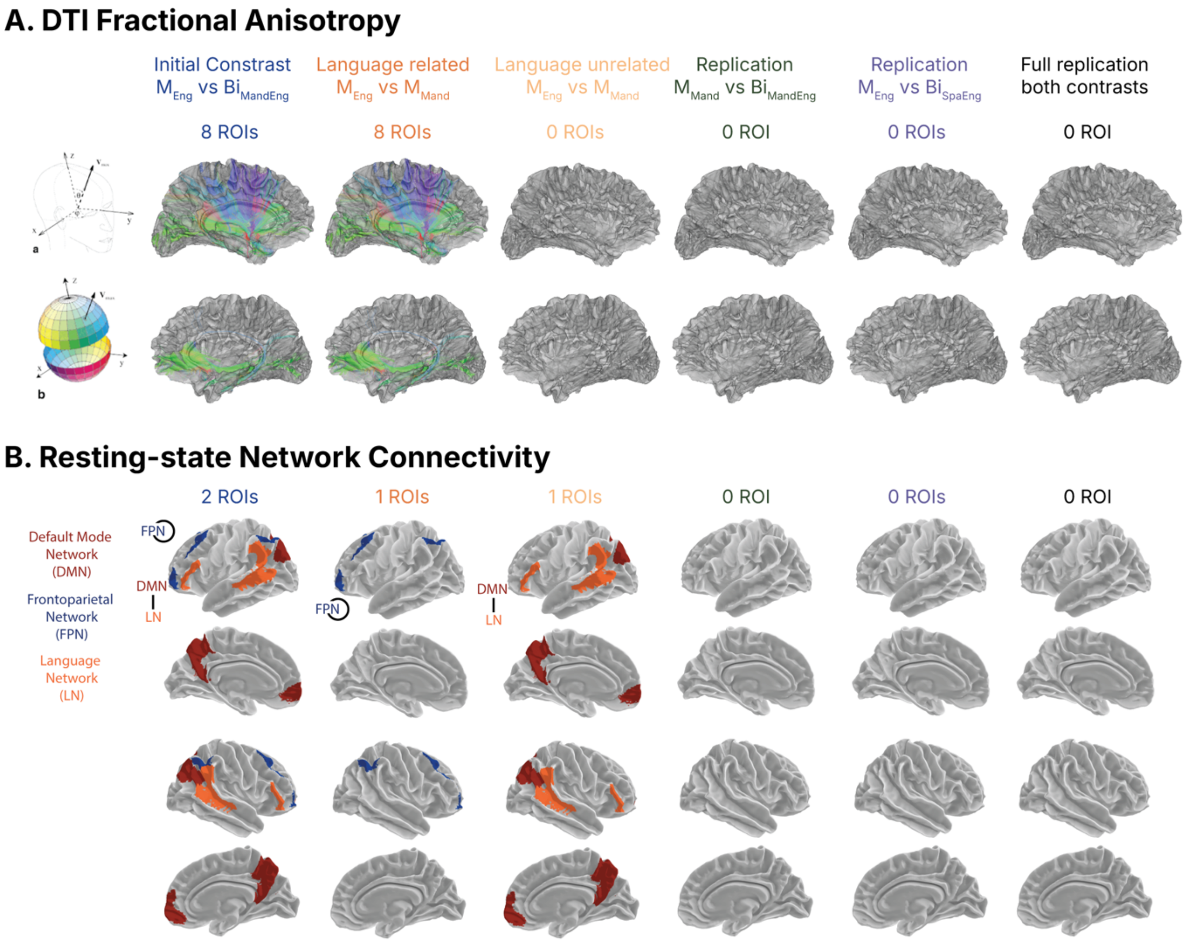


***Supplementary Figure 2. Ancestry-matched seeding: no white-matter or connectivity measure generalizes across populations.*** *Three-stage test for a generalizable effect of bilingualism, seeded from a contrast matched on ancestry and first language. Stage 1: candidate regions differing between Mandarin monolinguals and Mandarin–English bilinguals, OLS with age as covariate. No region survived FDR correction in any measure, so candidates were taken at uncorrected $p < .05$. Stage 2: candidates in which the same difference was reproduced between English and Mandarin monolinguals were removed as attributable to population background (replication Bayes factor BF_SA < 1/3), the remainder were retained. Stage 3: retained regions were tested for replication in two contrasts not used for selection: English monolinguals vs Mandarin–English bilinguals, and English monolinguals vs Spanish–English bilinguals, with BF_SA < 1/3 counted as successful replication. Columns, left to right: stage-1 candidates; removed at stage 2; retained; replication in the first contrast; replication in the second contrast; regions replicating in both. Colored regions meet that column’s criterion. a, Fractional anisotropy averaged within 76 FreeSurfer white-matter regions (8 at stage 1); rendered tracts pass through the identified regions in one example participant and are illustrative only. b, Resting-state connectivity among seven cortical networks (2 of 28 network pairs at stage 1). No measure replicated in both contrasts.*

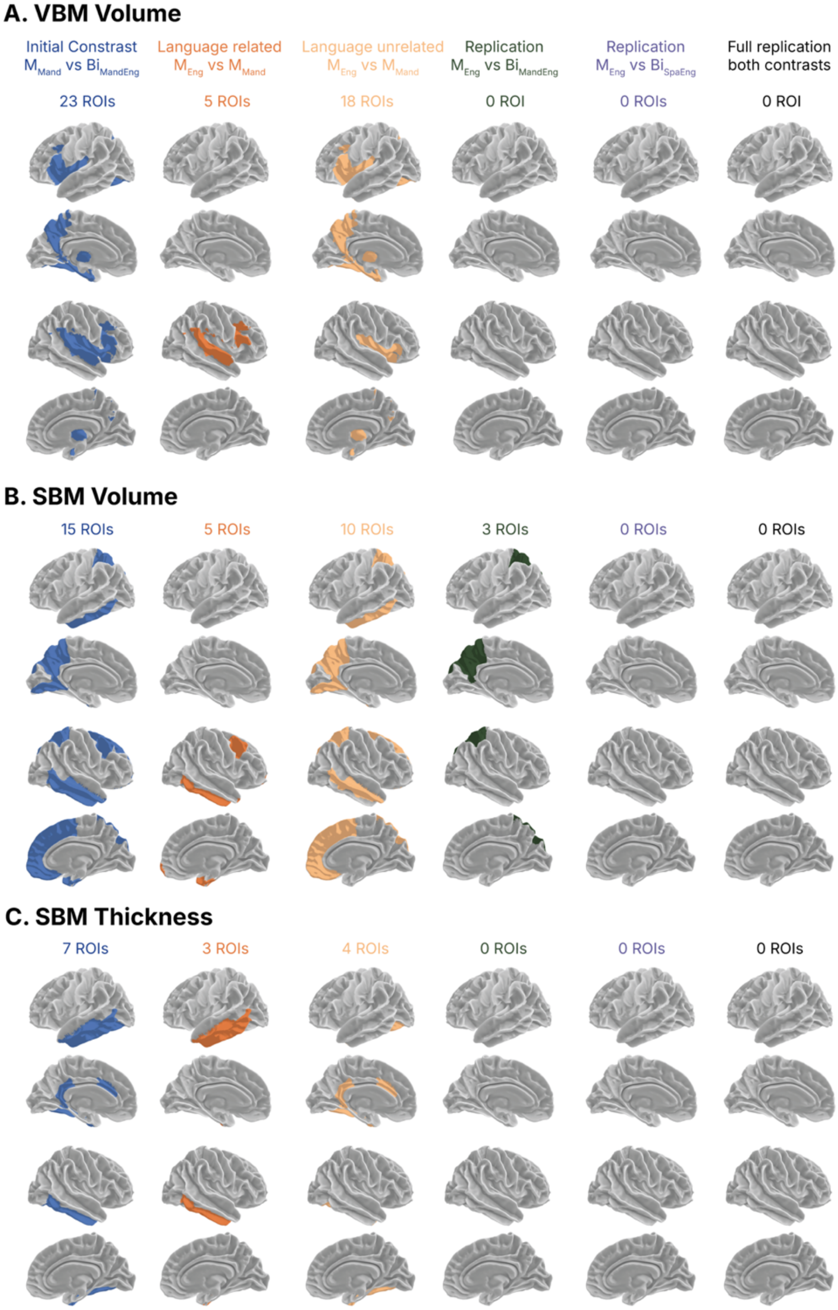


***Supplementary Figure 3. Ancestry-matched seeding with a continuous predictor: graded multilingualism does not predict structure across populations**. Three-stage test in which the composite multilingualism index (Chen & Blanco-Elorrieta, 2026; 0 = monolingual, 1 = native-like proficiency in multiple languages) replaces categorical group membership at every stage, seeded from a contrast matched on ancestry and first language. Stage 1: regions whose volume or thickness relates to the index within Mandarin monolinguals and Mandarin–English bilinguals combined, OLS with age as covariate. No region survived FDR correction, so candidates were taken at uncorrected $p < .05$. Stage 2: candidates in which the same relationship was reproduced within the two monolingual groups were removed as attributable to population background ($BF\_SA < 1/3$), the remainder were retained. Stage 3: retained regions were tested for replication within English monolinguals plus Mandarin–English bilinguals, and within English monolinguals plus Spanish–English bilinguals, with $BF\_SA < 1/3$ counted as successful replication. Columns, left to right: stage-1 candidates; removed at stage 2; retained; replication in the first contrast; replication in the second contrast; regions replicating in both. Colored regions meet that column’s criterion. a, VBM gray matter volume. b, SBM gray and white matter volume. c, SBM cortical thickness. No region replicated in both contrasts.*

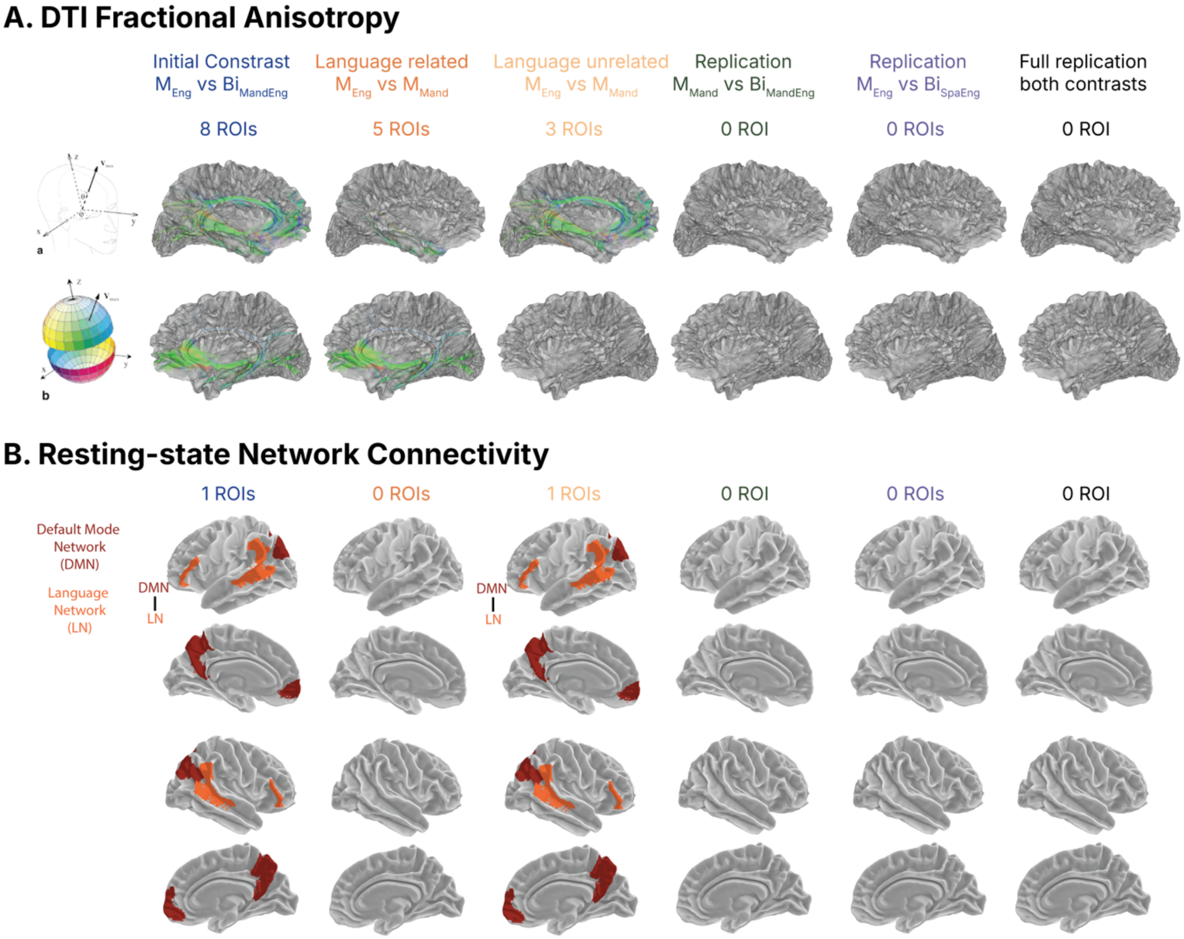


***Supplementary Figure 4. Ancestry-matched seeding with a continuous predictor: graded multilingualism does not predict white matter or connectivity across populations.*** *Three-stage test in which the composite multilingualism index (Chen & Blanco-Elorrieta, 2026; 0 = monolingual, 1 = native-like proficiency in multiple languages) replaces categorical group membership at every stage, seeded from a contrast matched on ancestry and first language. Stage 1: regions whose value relates to the index within Mandarin monolinguals and Mandarin–English bilinguals combined, OLS with age as covariate. No region survived FDR correction, so candidates were taken at uncorrected $p < .05$. Stage 2: candidates in which the same relationship was reproduced within the two monolingual groups were removed as attributable to population background (BF_SA < 1/3), the remainder were retained. Stage 3: retained regions were tested for replication within English monolinguals plus Mandarin–English bilinguals, and within English monolinguals plus Spanish–English bilinguals, with BF_SA < 1/3 counted as successful replication. Columns, left to right: stage-1 candidates; removed at stage 2; retained; replication in the first contrast; replication in the second contrast; regions replicating in both. Colored regions meet that column’s criterion. a, Fractional anisotropy averaged within 76 FreeSurfer white-matter regions; rendered tracts pass through the identified regions in one example participant and are illustrative only. b, Resting-state connectivity among seven cortical networks (28 network pairs). No measure replicated in both contrasts.*

| ROI name | measure | coef | stderr | p-value (uncorrected) | p-value (corrected) |
| --- | --- | --- | --- | --- | --- |
| Left lateral occipital | SBM Volume | 0.4625114 | 0.19043065 | 0.01674115 | 0.51305875 |
| Left parahippocampal | SBM Volume | -0.38975038 | 0.19461833 | 0.04763184 | 0.62484884 |
| Left posterior cingulate | SBM Volume | -0.45609697 | 0.19106669 | 0.01865668 | 0.51305875 |
| Left superior parietal | SBM Volume | 0.4859459 | 0.19222038 | 0.01286292 | 0.51305875 |
| Left Cerebellum Cortex | SBM Volume | -0.49811767 | 0.18829047 | 0.00933024 | 0.51305875 |
| Left Putamen | SBM Volume | -0.60381706 | 0.18707823 | 0.00163752 | 0.27019024 |
| Left Accumbens area | SBM Volume | -0.40285617 | 0.19265007 | 0.03877793 | 0.62484884 |
| Right Cerebellum Cortex | SBM Volume | -0.38176809 | 0.19126311 | 0.04835669 | 0.62484884 |
| Left lateral occipital (white matter) | SBM Volume | 0.4896681 | 0.19258782 | 0.01236957 | 0.51305875 |
| Left posterior cingulate (white matter) | SBM Volume | -0.41197552 | 0.19457328 | 0.0364449 | 0.62484884 |
| Right rostral anterior cingulate | SBM Thickness | -0.38867952 | 0.19263104 | 0.04600893 | 0.95884765 |
| Left middle occipital gyrus | VBM Volume | 0.436872 | 0.18865036 | 0.02239103 | 0.48658737 |
| Left putamen | VBM Volume | -0.56711492 | 0.18545909 | 0.00278823 | 0.14219965 |
| Right putamen | VBM Volume | -0.66221244 | 0.18210699 | 0.00041933 | 0.06415679 |
| Right Cerebellum Crus 1 | VBM Volume | -0.41867897 | 0.19257706 | 0.0318031 | 0.48658737 |
| Vermis 4_5 | VBM Volume | -0.40149743 | 0.19436526 | 0.04116565 | 0.52486209 |
| Vermis 6 | VBM Volume | -0.52270276 | 0.18835577 | 0.00646869 | 0.1979419 |
| Vermis 7 | VBM Volume | -0.53976399 | 0.19006897 | 0.00536223 | 0.1979419 |
| Vermis 8 | VBM Volume | -0.43311842 | 0.1919247 | 0.0259665 | 0.48658737 |
| Vermis 9 | VBM Volume | -0.42608042 | 0.19240959 | 0.02882314 | 0.48658737 |
| Right tVA (ventral anterior nucleus of the thalamus) | VBM Volume | -0.40735463 | 0.19357388 | 0.0375816 | 0.52272584 |
| Right tPuI (pulvinar nucleus of the Thalamus | VBM Volume | -0.45082186 | 0.19223339 | 0.02077851 | 0.48658737 |
| Left nucleus accumbens | VBM Volume | -0.57897883 | 0.18324969 | 0.00203232 | 0.14219965 |
| Right medial orbitofrontal | DTI | -0.44208653 | 0.19162989 | 0.02291108 | 0.98933534 |

***Supplementary Table 1. Extreme-groups analysis, categorical predictor.*** *Regions differing between the 28 strict monolinguals, who reported no knowledge of any language other than their native one, and the 28 participants with the highest multilingualism scores ($\geq 0.25$, the value of a perfectly balanced bilingual), from OLS regression with age as covariate, at uncorrected $p < .05$. None survived FDR correction across regions within each measure (Benjamini–Hochberg). Coefficients are group differences in standardized units; volume refers to gray matter unless noted.*

| ROI name | measure | coef | stderr | p-value (uncorrected) | p-value (corrected) |
| --- | --- | ---: | ---: | ---: | ---: |
| Left posterior cingulate | SBM Volume | -1.5236582 | 0.73798775 | 0.0412691 | 0.7761505 |
| Left precuneus | SBM Volume | 1.75490228 | 0.73012767 | 0.01787833 | 0.7761505 |
| Left superior parietal | SBM Volume | 1.60009124 | 0.74344498 | 0.03352302 | 0.7761505 |
| Right entorhinal | SBM Volume | -1.5455598 | 0.74344651 | 0.03990912 | 0.7761505 |
| Right inferior temporal | SBM Volume | -1.5630098 | 0.74584288 | 0.03836832 | 0.7761505 |
| Left Cerebellum Cortex | SBM Volume | -1.5541201 | 0.73044121 | 0.03555998 | 0.7761505 |
| Left Putamen | SBM Volume | -1.5900235 | 0.73563309 | 0.03279064 | 0.7761505 |
| Left choroid plexus | SBM Volume | -1.5521075 | 0.7301168 | 0.03571397 | 0.7761505 |
| Left lateral occipital (white matter) | SBM Volume | 1.53291839 | 0.74642546 | 0.04233548 | 0.7761505 |
| Left precuneus (white matter) | SBM Volume | 1.49241314 | 0.74842924 | 0.04857538 | 0.78747035 |
| Left caudal anterior cingulate | SBM Thickness | -1.902934 | 0.73973149 | 0.01140591 | 0.77560205 |
| Right rostral anterior cingulate | SBM Thickness | -1.501539 | 0.73930723 | 0.04462229 | 0.96536337 |
| Left middle occipital gyrus | VBM Volume | 1.79152852 | 0.72174579 | 0.01454064 | 0.55617953 |
| Left putamen | VBM Volume | -1.472443 | 0.72789248 | 0.04546696 | 0.85425583 |
| Right putamen | VBM Volume | -1.8256813 | 0.71878393 | 0.01245714 | 0.55617953 |
| Vermis 7 | VBM Volume | -2.0323047 | 0.73064068 | 0.0063497 | 0.55617953 |
| Right tPuI (pulvinar nucleus of the Thalamus | VBM Volume | -1.5792655 | 0.7409764 | 0.03524848 | 0.85425583 |
| Left nucleus accumbens | VBM Volume | -1.9163617 | 0.71146326 | 0.00815667 | 0.55617953 |
| Dorsal raphe nucleus | VBM Volume | -1.5537812 | 0.740267 | 0.03806865 | 0.85425583 |
| Left transverse temporal | DTI | 1.49977464 | 0.73913516 | 0.04484159 | 0.97320745 |
| Visual Network-DorsalAttention Network | Connectivity Network | 1.50032374 | 0.75001771 | 0.04790023 | 0.93067305 |

***Supplementary Table 2. Extreme-groups analysis, continuous predictor.*** *Regions whose value relates to the multilingualism index (Chen & Blanco-Elorrieta, 2026) within the same 56 participants, from OLS regression with age as covariate, at uncorrected* $p < .05$. *None survived FDR correction across regions within each measure (Benjamini–Hochberg). Coefficients are change in the standardized measure per unit of the index; volume refers to gray matter unless noted.*
